# Lytic cell death recognition using teacher-student pseudo-labeling

**DOI:** 10.64898/2026.12.19.775486

**Authors:** Paulina Kaczyńska, Nazanin Amirinejad, Zbigniew Korwek, Wiktor Prus, Maciej Czerkies, Tomasz Lipniacki

## Abstract

Lytic cell deaths frequently have immunogenic potential and play a key role in infections and cancer. Several distinct types of cell death, including pyroptosis, secondary necrosis, and necroptosis, converge on the formation of a lytic bubble, identification of which aids in cell death classification. Here, we propose a teacher–student pseudo-labeling pipeline that reduces manual annotation effort and enables lytic cell death classification from brightfield images. We observe that models incorporating fluorescent death markers (propidium iodide and CellEvent) achieve high performance (PR AUC ≈ 0.97) when trained on as few as 125 manually annotated cells, whereas brightfield-only models require much larger training dataset. To overcome this limitation, we train a teacher model using both brightfield and fluorescence data to generate pseudo-labels for thousands of unlabeled cell tracks. A student model is subsequently trained on a combination of manually annotated and pseudo-labeled brightfield images. We demonstrate that incorporating pseudo-labels improves the performance of brightfield-only models compared with those trained solely on manual annotations, substantially reducing manual labeling effort. Our work provides a scalable framework for morphological cell death classification and demonstrates the potential of pseudo-labeling to transfer knowledge from marker-rich to marker-poor biological imaging datasets. The single-cell image dataset and associated code are publicly available on HuggingFace and Github, respectively.

**Author summary:** Lytic cell deaths frequently have immunogenic potential and play important roles in immune responses to cancer and viral or bacterial infections. Here, we developed a machine-learning approach and software to detect cells exhibiting lytic morphology using brightfield microscopy. We found that incorporating fluorescent markers of nuclear morphology, membrane permeabilization, and caspase-3/7 activation enables accurate classification using a small manually annotated dataset, whereas training on brightfield images alone requires substantially more annotations. We therefore developed a teacher–student approach in which a teacher model trained on all available imaging channels generates pseudo-labels for a much larger dataset, subsequently used to train a brightfield-only student model. We demonstrate that incorporating these pseudo-labels improves classification performance compared with training on manual annotations alone. Our approach reduces the number of manually annotated cells required by approximately tenfold without compromising classification accuracy and may be applicable to other cell-imaging tasks.

## Introduction

In disease, lytic cell deaths are of particular interest due to their ability to promote inflamatory and immune responses and to influence the surrounding microenvironment [1], [2]. A common feature of immunogenic deaths, which include pyroptosis, secondary necrosis, and necroptosis, is the formation of large membrane bubbles, leading to the release of cytoplasm context into the extracellular space [3, 4]. Pyroptosis has been increasingly shown to be of critical importance in numerous pathological conditions, such as viral and bacterial infection, the development of sepsis, and cancer [5, 6] [7].

Detection of the lytic bubble, supported by observation of dedicated fluorescent markers in live confocal experiments, can aid the classification of cell death. [8]. The marker-based approach alone can be effective only when the molecular pathways leading to lytic bubble formation have been well characterized, which is not always the case. Of note, even in the case of pyroptosis, several distinct pathways can be involved: the process can be mediated by the inflammasome, leading to activation of Gasdermin D by caspase 1, or by inflammasome-independent pathways mediated by caspases 3/7, which activate Gasdermin E while inhibiting Gasdermin D [3, 4]. In secondary necrosis, caspase 3/7 are activated well before membrane rupture, whereas necroptosis is caspase-independent. Nevertheless, a common property of these forms of cell death is immunogenicity associated with release of cytoplasmic contents into extracellular space. Adding to that, caspase-3/7 activation may accompany both immunogenic death and non-immunogenic apoptosis. Therefore, classification of cell death types based solely on fluorescent markers can be ambigous. Another drawback of fluorescent markers is that their use reduces the number of channels available to visualize other aspects of the disease process. The morphological analysis can offer an alternative or complementary strategy that reduces reliance on markers.

To reduce the burden of manual annotation, machine-learning methods have been developed to detect dying cells, primarily focusing on apoptosis or on binary discrimination between dying and non-dying cells. Pulfer et al. used a transformer-based architecture to detect a presumed apoptotic MCF10A cells expressing nuclear marker H2B-miRFP703 following doxorubicin treatment [9]. Manual annotations relied on nuclear shrinkage and chromatin condensation, features that are not exclusive to apoptosis. Wu et al. developed a marker-free approach to detect apoptotic bodies and associate them with dying cells [10].

Other studies distinguish multiple cell death modalities. Kabir et al. classified apoptotic, necrotic, and other non-apoptotic cells using time-resolved lensless digital holography [11]. Centofanti et al. trained a convolutional neural network (CNN) to distinguish apoptosis, necroptosis, and pyroptosis using single-frame differential interference contrast microscopy images [12]. Lippincott et al. classified apoptosis- and pyroptosis-associated cellular morphologies using multichannel fixed-cell fluorescence imaging and a two-layer perceptron trained on extracted morphological features [13]. In these studies, cell death modalities were assigned based on pharmacological treatments or well-level secretome measurements rather than manual classification of individual cells. This reduces annotation effort but assumes that cells within a given experimental condition predominantly undergo the same assigned death modality, and that classifier is not using other features associated with given experimental condition in addition to cell morphology.

In contrast, Vicar et al. manually distinguished apoptotic and lytic cell death phenotypes using time-lapse microscopy and fluorescent markers, subsequently training a support vector machine (SVM) on quantitative-phase features [14]. More recently, Wang et al. developed a Vision Transformer trained on 26,565 manually classified single-cell brightfield images, distinguishing apoptotic, pyroptotic, and other phenotypes [15]. Their annotations combined morphological assessment with experimentally characterized treatment conditions, but the complete training dataset is not publicly available.

Cell death clasification can be performed using single frames [12, 15] or image sequences which explicitly incorporates temporal information about dynamic cell death process [9, 11, 14, 16]. Where the two approaches have been compared on the same data, the temporal approach performed better; a bidirectional long short-term memory (LSTM) network raised phase-contrast apoptosis detection accuracy from about 89% to 94% and stabilised predictions across frames [16], and in ADeS a per-frame CNN reached 74% accuracy against 91–98% for models trained on five-frame windows [9]. An additional benefit of temporal approach is that it allows cell death to be related to other processes, such as expression of viral proteins or binding of Natural Killer (NK) cell.

The burden of manual training set labeling can be reduced with help of pseudo-labeling, a machine learning technique in which an initial (teacher) model, trained on a small amount of manually labeled data, predicts pseudo-labels for a large pool of unlabeled data, which are then used to train (student) model. [17, 18]. These pseudo-labeled examples are subsequently incorporated into training, allowing the student model to exploit information contained in both manually and automatically labeled datasets. [19, 20]. During student training, losses from manually annotated and automatically annotated data are combined with a certain balancing coefficient [17]. A widely used refinement is confidence thresholding, where only pseudo-labels for which the teacher model is confident are retained [21], thereby reducing error introduced by incorrect pseudo-labels [22]. The student may share the same architecture as the teacher or employ a different architecture better suited to the target deployment scenario [20]. Pseudolabeling approach is particularly effective when teacher model has access to additional image modalities, such as fluorescent channels not available to the student. [23, 24], [25]. In such a case, a teacher trained on relatively small manually labeled dataset could label larger dataset to train student that is restricted to a set of modalities (for example, brightfield only).

Pseudo-labeling is well established in biomedical and microscopy image segmentation, where dense annotation is prohibitively expensive: it has been used for scribble-supervised cell segmentation [26], for histopathological image segmentation [27], and for microstructure segmentation in materials science [28]. Related semi-supervised strategies have likewise been applied to electron microscopy image analysis [29], and student–teacher pseudo-labeling has been used for classification of stem cell microscopy images [30]. It has, however, been applied far less often to single-cell classification in live-cell imaging, and, to our knowledge, has not been applied to cell-death phenotyping across imaging channels.

In this work we constructed a dataset and trained machine learning models to perform lytic bubble detection on single-cell crops extracted from microscopic images. The manually labeled dataset can be accessed on HuggingFace platform. We included one preceding and one following frame in each crop after observing that this leads to improved performance. We also published the automatically mined dataset labeled by the models trained on the manually labeled data.

We showed how the model generalizes to unseen experimental conditions and how it performs, when trained on only the subset of available channels. Our data contain both lytic and non-lytic deaths. The former, identified by the presence of the lytic bubble, are regarded as pyroptosis, due to the fact that observed morphology better matched the description of pyroptosis than of ferroptosis [31] and that necroptosis is not expected in the studied A549 cell line due to a minimal RIPK3 expression [32].

Finally, we showed how to tackle the problem of limited annotation data. We observed that training on brightfield channel only, which is desirable for practical applications, requires a large training set. However, the inclusion of fluorescent channel associated with cell death marker allows to train model using small manually labeled dataset. We therefore adopted a teacher–student pseudo-labeling strategy. A teacher model was first trained using all available imaging channels and then used to generate pseudo-labels for a substantially larger set of unlabeled cell crops. Finally, student model was trained using only brightfield images (or brightfield plus a readily available nuclear channel).

## Materials and methods

### Cell lines and culture conditions

A549, NK-92 and MDCK cell lines were purchased from ATCC. A549 human lung epithelial cells were cultured in F-12K medium (Thermo Fisher Scientific, cat. 21127030), while MDCK cells were maintained in Dulbecco’s modified Eagle’s medium (DMEM) (Thermo Fisher Scientific, cat. 41965039); both media were supplemented with 10% fetal bovine serum (FBS) (Thermo Fisher Scientific, cat. A3840402) and penicillin–streptomycin antibiotic mixture (Thermo Fisher Scientific, cat. 15070063). A549 cell line stably expressing nuclear marker H2B–miRFP703 was generated by co-transfection with the pBrH2B–miRFP703 donor vector and a helper plasmid encoding a hyperactive piggyBac transposase (kindly provided by Oliver Pertz, see Dessauges et al. [33] using Lipofectamine LTX and Plus reagents (Thermo Fisher Scientific, cat. 15338100) and according to the manufacturer’s instructions. Stably transfected cells were selected with 8 *µ*g/mL blasticidin (Thermo Fisher Scientific, cat. A11139-03) for several days. The human natural killer cell line NK-92 was maintained in Alpha-minimum essential medium (*α*-MEM; Thermo Fisher Scientific, cat. 12000-014) supplemented with 12.5% FBS/HS (Thermo Fisher Scientific, cat. 16050122), 0.2 mM myo-inositol (Sigma-Aldrich, cat. I7508), 0.1 mM 2-ME (Thermo Fisher Scientific, cat. 21985023), 0.02 mM folic acid (Sigma-Aldrich, cat. F8758) and 40 ng/mL interleukin-2 (IL-2) (Thermo Fisher Scientific, cat. 200-02). All cell lines were cultured at 37 *^◦^*C in a humidified atmosphere containing 5% CO_2_. A549 and MDCK cells were cultured as monolayers up to 90% confluency, whereas NK-92 cells were maintained in suspension at a density not exceeding 3 × 10^5^ cells/mL.

### Virus amplification, isolation, and quantification

Influenza A virus strain A/PR/8/34 (H1N1) was purchased from ATCC and amplified in MDCK cells. Cells were seeded in 225 cm^2^ tissue culture flasks (Falcon) and cultured for 2–3 days until approximately 90% confluent. Following a wash with phosphate-buffered saline (PBS), cells were inoculated with 10 mL of virus suspension at a multiplicity of infection (MOI) of approximately 0.05. Virus growth medium consisted of basal MEM supplemented with 0.3% bovine serum albumin (BSA) and 1 *µ*g/mL TPCK-treated trypsin. After adsorption for 2 h at 37 *^◦^*C with occasional agitation, additional growth medium was added to bring the total volume to 40 mL per flask. Cultures were incubated at 37 *^◦^*C until cytopathic effects were evident in at least 80% of cells, typically after approximately 3 days.

Virus-containing supernatants were harvested and clarified by centrifugation at 3,000 × *g* for 20 min at 4 *^◦^*C. A 50% (w/v) polyethylene glycol 6000 (PEG 6000, Sigma-Aldrich, cat. 81260) stock solution in NT buffer (150 mM NaCl, 50 mM Tris-HCl, pH 7.5) was added to a final PEG concentration of 10%. Samples were gently stirred for 90 min at 4 *^◦^*C and centrifuged at 3,250 × *g* for 20 min at 4 *^◦^*C. After discarding the supernatant, samples were centrifuged again to remove residual fluid. The viral pellet was resuspended in 1 mL of NT buffer, aliquoted, and stored at −80 *^◦^*C.

Infectious virus titers were determined by immunofluorescence assay. MDCK cells were grown on coverslips to 90–100% confluence, washed with PBS, and inoculated in duplicate with serial virus dilutions ranging from 10*^−^*^3^ to 10*^−^*^6^ in virus growth medium. Following a 2 h adsorption period with occasional agitation, the inoculum was replaced with fresh growth medium, and cells were cultured for 16 h. Cells were then washed with PBS, fixed with 4% formaldehyde for 20 min at room temperature, and stained using a standard immunofluorescence protocol with an anti-influenza A virus nucleoprotein antibody (clone C43, 1:400; Abcam, cat. ab128193). Immunopositive cells were counted using a Leica SP5 confocal microscope. Virus titers, expressed as infectious particles/mL, were calculated by dividing the mean number of infected cells by the product of the fractional virus dilution and the inoculum volume in milliliters.

### Reagents and treatments

Following seeding, cells were cultured overnight in complete growth medium prior to all treatments. Before stimulation or infection, the culture medium was replaced with antibiotic-free F-12K medium supplemented with 2% FBS.

For chemical stimulation, cells were treated with poly(I:C) (Sigma-Aldrich, cat. P9582) at 0.1 *µ*g/mL or cisplatin (Sigma-Aldrich, cat. 232120) at 10 *µ*M. Poly(I:C) was delivered using Lipofectamine LTX and Plus reagents (Thermo Fisher Scientific, cat. 15338100) according to the manufacturer’s protocol, with modifications. Briefly, poly(I:C) was mixed with Plus reagent diluted in serum-free F-12K medium and then combined with Lipofectamine LTX diluted in serum-free F-12K medium. Lipid–poly(I:C) complexes were allowed to form for 20 min at room temperature before being added to the cells.

For viral infection experiments, A549 cells were infected with influenza A virus (IAV) strain A/PR/8/34 (H1N1) at a multiplicity of infection (MOI) of 0.1 or 1, as specified for each experiment. In experiments involving co-culture with NK-92 cells, effector cells were added 4 h post-infection (simultaneous adding NK cells and NK cells media inhibits infection) at an effector-to-target (E:T) ratio of 1:1. To maintain NK-92 cell viability, the culture medium was supplemented with NK-92 growth medium to achieve a final concentration of 12.5% FBS/HS and 20 ng/mL IL-2.

For live-cell imaging, cell death was monitored using propidium iodide (BD Biosciences, cat. 51-66211E), caspase 3/7 activation was assessed by CellEvent (Thermo Fisher Scientific, cat. C10423) and Nuclei were visualized using Hoechst staining or, in cells expressing H2B–miRFP703, by directly imaging H2B–miRFP703 fluorescence in the DRAQ5 channel.

### Western blot analysis

Cells were lysed directly in Laemmli sample buffer and boiled for 10 min at 95 *^◦^*C. Protein samples were resolved by SDS–PAGE (4–15% Mini-PROTEAN™ TGX Stain-Free™ Protein Gels, Bio-Rad) and subsequently transferred onto nitrocellulose membranes using a semi-dry Trans-Blot Turbo Transfer System (Bio-Rad). Following transfer, membranes were blocked for 1 h at room temperature with 5% (w/v) bovine serum albumin (BSA) in Tris-buffered saline containing 0.1% Tween-20 (TBST).

Membranes were then incubated overnight at 4 *^◦^*C with primary antibodies diluted in 5% BSA in TBST: anti-Gasdermin E (clone E2X7E, 1:1,000; Cell Signaling Technology, cat. 19453), anti-Gasdermin D (clone E8G3F, 1:1,000; Cell Signaling Technology, cat. 97558), and anti-cleaved Caspase-3 (Asp175, 1:1,000; Cell Signaling Technology, cat. 9664). After washing with TBST, membranes were incubated for 1 h at room temperature in the dark with DyLight 800 4× PEG-conjugated goat anti-rabbit IgG (H+L) secondary antibody (1:10,000; Thermo Fisher Scientific, cat. SA5-35571) and hFAB Rhodamine anti-glyceraldehyde-3-phosphate dehydrogenase (GAPDH) primary antibody (1:10,000; Bio-Rad, cat. 12004168) for direct loading control detection. Following final washes in TBST, multiplex fluorescent signals were acquired using a ChemiDoc MP Imaging System (Bio-Rad).

### Experimental design and live-cell imaging

For construction of the lytic bubble annotation dataset and training of the models, data from seven independent live-cell imaging experiments were used (Table 1). Some experiments contributed multiple wells under the same or different experimental conditions. Experiments were performed in black-walled 96-well plates seeded at a density of approximately 18,000 cells per well and treated as described above with poly(I:C), cisplatin or infected with IAV. Time-lapse images were acquired using an Operetta CLS high-content imaging system (Perkin-Elmer) equipped with a 20x/0.4 NA objective under controlled environmental conditions (37 *^◦^*C, 5% CO_2_). Imaging was performed at intervals of 3–8 min (ranging from 3 min 17 s to 7 min 54 s, depending on the experiment) over total durations of 44–68 h. Acquired channels included propidium iodide (PI), CellEvent Caspase-3/7 Green (Alexa Fluor 488 channel) (CE), nuclear channel (Hoechst or H2B-miRFP703) (NUC), brightfield (BF) and digital phase contrast (DPC). Not all experiments contain DPC channel, so it is excluded from the training.

**Table 1.**
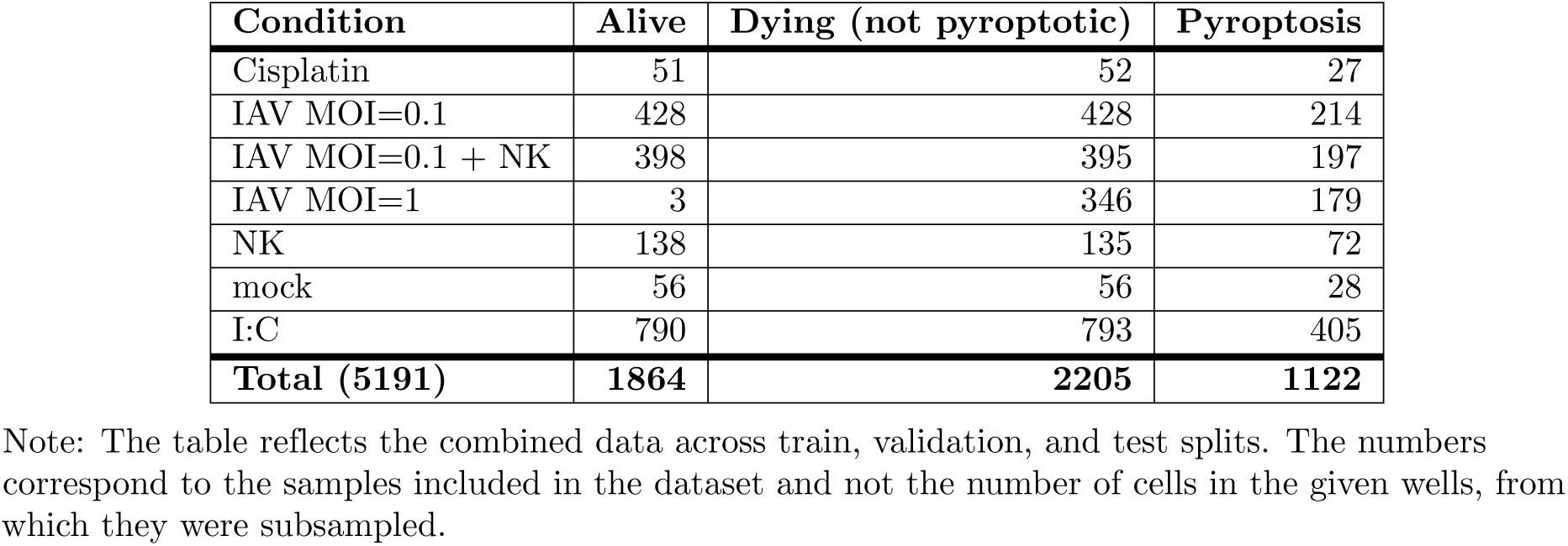
Summary of dataset composition by biological condition.

### Dataset creation

The data were preprocessed and later annotated manually in the following procedure. Firstly, the microscopic data from Operetta were flat-field corrected to eliminate brightness difference between FOV center and its boundaries, multiple fields of view were stitched together, images were normalized and downscaled to 8-bit images. Then, nuclear contour detection based on the nuclear channel was performed using ShuttleTracker software [34]. Based on the intensity of propidium iodide within nuclear contours, cells were divided into either dying or living.

Later, the live images were viewed with the use of Napari [35] library and the annotator marked the moment of the start of lytic bubble formation. The positive class is the start of lytic bubble formation. A negative class is a dying cell, which does not form the lytic bubble anywhere during its track or a living cell that does not form a lytic bubble later. Negative class is extracted automatically, as the cells not labeled as positive. For the purpose of model training, it would be beneficial if both the living cells and cells that die without lytic bubble formation from different conditions were represented in the negative class. However, in our experiemntal conditions, such a split was not always achievable, as can be seen in Table 1. Especially for IAV MOI=1, the number of cells that were labeled as alive was too small to extract more than 3 samples.

The dataset was divided into train split (80%), validation split (10%) and test split (10%).

Fig. 1 shows an example sample from the dataset depicting a cell undergoing pyroptosis and forming a lytic bubble in the process. Fig. S2 shows a dying cell not undergoing pyroptosis.

**Fig 1.**
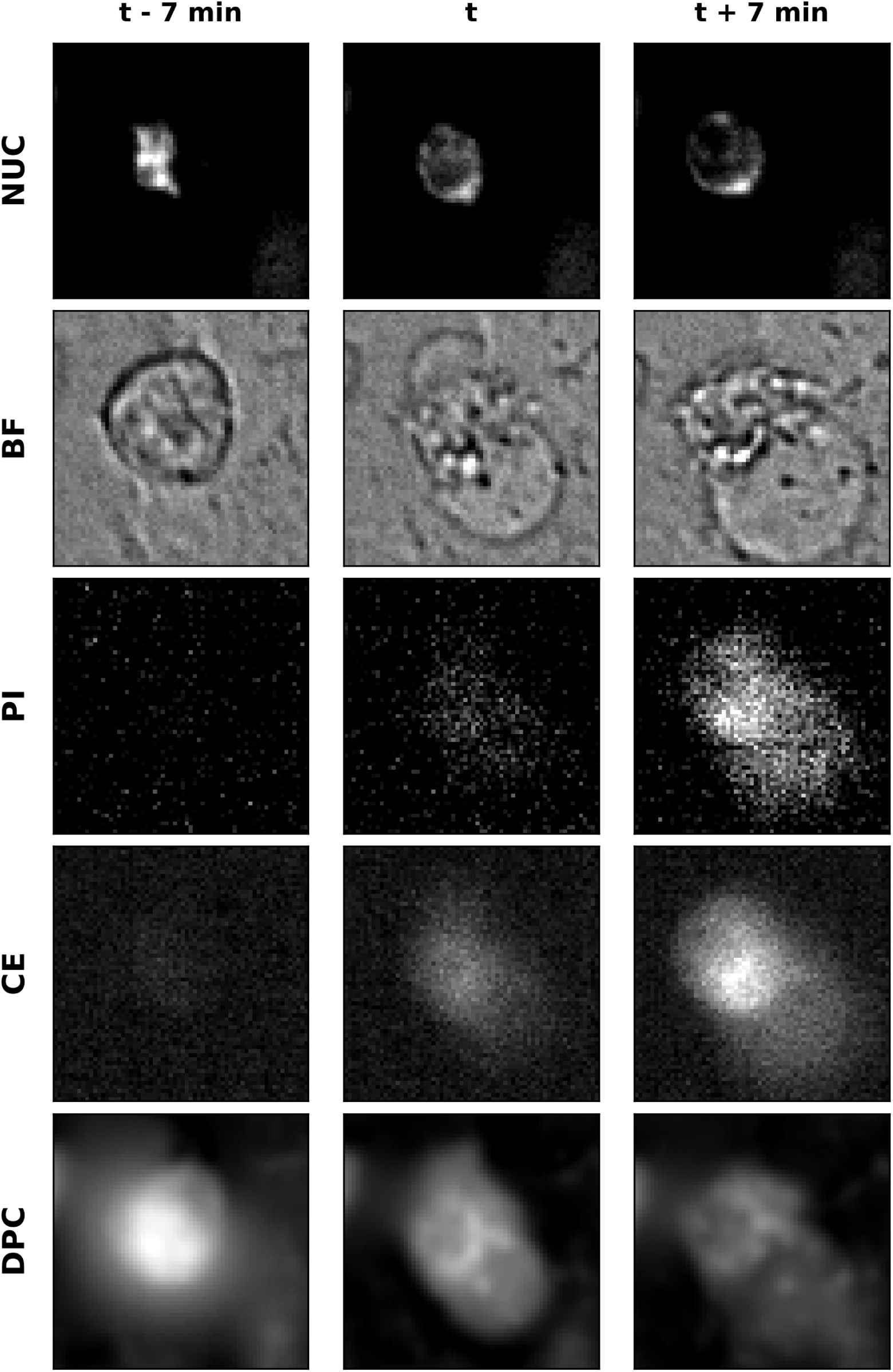
An example five-channel image sequence showing formation of pyroptotic bubble. Frames are centered on the nuclei of the cell of interest. The middle timepoint shows transient stage of lytic bubble formation. On the bright field, the bubble contour is visible. On PI and CE channels pyroptosis manifest by rapid growth of intensity in the vicinity of nucleus and formation of bright area within the bubble visible in brightfield. The bubble is slightly lighter than the background. The DPC channel was not included in the training.

Then, the images were cropped to 64 x 64 pixels (38*µm* x 38*µm*) centered on the cell of interest. One previous and one consecutive timeframe was included. In one case, where the experiment had a smaller timeframe than 7 minutes, the frame closest to 7 minutes was included. After training the initial models, the dataset correction was performed: human annotator reviewed the cases, in which the both architectures were consistentely mistaken. These cases (203 samples) were appropriately relabeled.

### Backbones

The models were trained for the task of the binary classification of the lytic bubble formation in the cell depicted at the center of the image. Centers of cells were identified with the use of the nuclei channel.

Two backbones were compared. The first was a small CNN trained from scratch: a learnable InstanceNorm3d, a 3D convolution (5 → 16, 3 × 3 × 3, no padding) that reduces the three time points to one, with BatchNorm, ReLU and 1 × 2 × 2 max-pooling, two 2D blocks (16 → 32, 32 → 64, 7 × 7 kernels, BatchNorm, ReLU, 2 × 2 max-pool), global average pooling, a 64-unit fully connected layer with ReLU and dropout (*p* = 0.3), and a single logit (0.13 × 10^6^ parameters). When the model was trained on a single timepoint, the first layer was replaced by 2D convolution. The second model was ViT-B/16 (12 blocks, 768-dimensional embedding, 12 heads; 85.8 × 10^6^ parameters) initialised from ImageNet weights and fine-tuned end to end. Each crop is standardised per source channel—mean and standard deviation taken jointly over the three time points and both spatial axes —and a 3D convolution (*C* → 3, kernel 3 × 3 × 3, padding 0 × 1 × 1) collapses the channel and time axes into the three planes the pretrained patch embedding expects; the resulting 64 × 64 image is upsampled bilinearly to 224 px. The merge convolution is initialised so that a given output plane is the channel-mean of a given time point, reproducing a direct time-to-RGB mapping when a single channel is used. When ViT is trained on a single timepoint images, the 3D convolution is dropped and the standard unmodified backbone is used. Both backbones were optimised with AdamW [36] (weight decay 10*^−^*^4^) under a binary cross-entropy loss with class-balanced sampling, at a constant learning rate of 3 × 10*^−^*^5^ for the ViT and 10*^−^*^3^ for the custom CNN; the ViT was trained in mixed precision with gradient accumulation keeping the effective batch at 128. The rationale behind using the smaller model is not only the time of training and inference; due to bias-variance trade off it should have greater generalization.

During training, the data are sampled to balance the classes. Training minimizes binary cross-entropy loss *ℓ*:

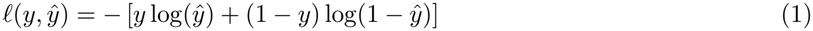

where *y* are {0, 1} labels and *ŷ* ∈ (0, 1) are model predictions.

Following augmentations are used: horizontal and vertical flip, affine transformation, change of offset, brightness and contrast of a random channel.

Training was performed with early stopping, using the following procedure: Model performance (PR-AUC) was evaluated on the validation set every 10 epochs. If the validation PR-AUC exceeded the highest value achieved so far, the model checkpoint was saved, and the patience counter was reset to zero. Otherwise, the patience counter was increased by one. Training was terminated when the counter reached 5, corresponding to 50 epochs without improvement, and the result of the best checkpoint on the test split is reported.

To check the generalizability of the models to new conditions, we divided the wells into groups depending on the experimental conditions and performed training, leaving one experimental condition out.

As an external point of comparison we evaluated Deeptosis [15], a classifier of apoptosis and pyroptosis that couples Cellpose segmentation to a ViT-B/16 operating on single brightfield frames. The model was run on a single NVIDIA GeForce RTX 4080.

### Pseudo-labeling

We observe that models using only (readily available) BF or BF+NUC channels require large datasets for training. This this is in contrast to models using all four channels that achieve high PR ROC even after training on small dataset. Therefore we trained either custom CNN or ViT-B/16 model on manually annotated data with four channels and employ each as ”teacher” to label more examples that were not labeled by the annotator. Teachers prediction *ŷ* ∈ (0, 1) are binarized to {0, 1} labels 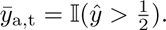. Such pseudo-labeled dataset (refered to as automatic) is used to train a “student” models using only BF or BF+NUC channels. Student training on teacher labeled dataset minimizes cross-entropy loss *ℓ*_A_(*ȳ*_a,t_*, ŷ*_a,s_), where *ŷ*_a,s_ are student predictions.

In most cases the student performance can be increased, when training is based simultaneously on automatic (pseudo-labeled) and manually labeled datasets. In this case the in each epoch, the inference is performed on both sets. In each batch cross-entropy loss L results from the manual and pseudo-labeled dataset included with respective weights α and 1 − α.

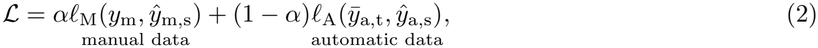

where *ℓ*_M_ is the binary cross entropy between the human-annotated manual labels *y*_m_ and student’s prediction *ŷ*_m,s_ on these manually annotated data. The coefficient α = 1 implies that student model is trained only on manually labeled data. The manual component is sometimes described as coming from supervised learning and automatic component from unsupervised [18].

Confidence thresholding is an approach, where pseudo-labelled examples are restricted only to cases, where teacher predictions are above some threshold of certainty.

To show a simple example of pseudo-labeling at work, we firstly train a teacher on 3% of manually annotated data and then relabel the whole dataset to see how training on pseudolabels compares to manual labels.

However, the manual dataset was curated by a human. For example cases which annotator could not confidently assign to either class were excluded. Due to this, we show how pseudo-labeling works on data, which are sampled automatically from a population not curated by a human. In order to limit memory usage, we label the same amount of positive and negative examples, using reservoir sampling in order to have all parts of the experiment represented equally. To further limit computational cost, this approach does not rely on tracks, only cell segmentation. We ask, whether such lower quality data that can be simply extorted from a large pool of data not seen by a human can still improve the model’s performance.

## Results

### Proteolytic processing of caspase-3 and gasdermins D and E

To characterize the possible cell death modes induced by IAV infection, poly(I:C) and cisplatin stimulation, and NK-mediated cytotoxicity (studied in live confocal experiments), we examined caspase-3 processing and the proteolytic cleavage of GSDMD and GSDME (Fig. 3). Inflammatory caspases cleave full-length GSDMD (55 kDa) to release a pore-forming N-terminal fragment (approximately 30 kDa) that executes pyroptosis [37]. In contrast, caspase-3-mediated cleavage of GSDMD within its N-terminal domain (at Asp87) generates an inactive 43 kDa fragment, thereby suppressing GSDMD-mediated pyroptosis [38]. Conversely, caspase-3 cleaves GSDME within its interdomain linker to release a pore-forming N-terminal fragment (approximately 30 kDa), which may redirect apoptotic cell death toward pyroptosis [39]. Immunoblot analysis at 12 and 24 h post-treatment revealed that IAV infection of A549 cells led to caspase-3 processing accompanied by activating cleavage of GSDME and inhibitory cleavage of GSDMD, with both effects being more pronounced in the presence of NK-92 cells (**A**). Poly(I:C) stimulation and cisplatin treatment resulted in similar caspase-3 and gasdermin cleavage patterns, indicating pyroptosis or apoptosis (**B**). These observations are consistent with previous reports of GSDME-mediated pyroptosis in epithelial and cancer cells [40–42]. In contrast, co-culture of uninfected A549 cells with NK-92 cells resulted in relatively weak GSDME cleavage and a distinct caspase-3 processing pattern. Although NK cells can induce both apoptosis followed by secondary necrosis [43] and GSDME-mediated pyroptosis [44], the limited GSDME cleavage observed in this condition suggests that secondary necrosis may contribute to the observed lytic cell deaths.

**Fig 2.**
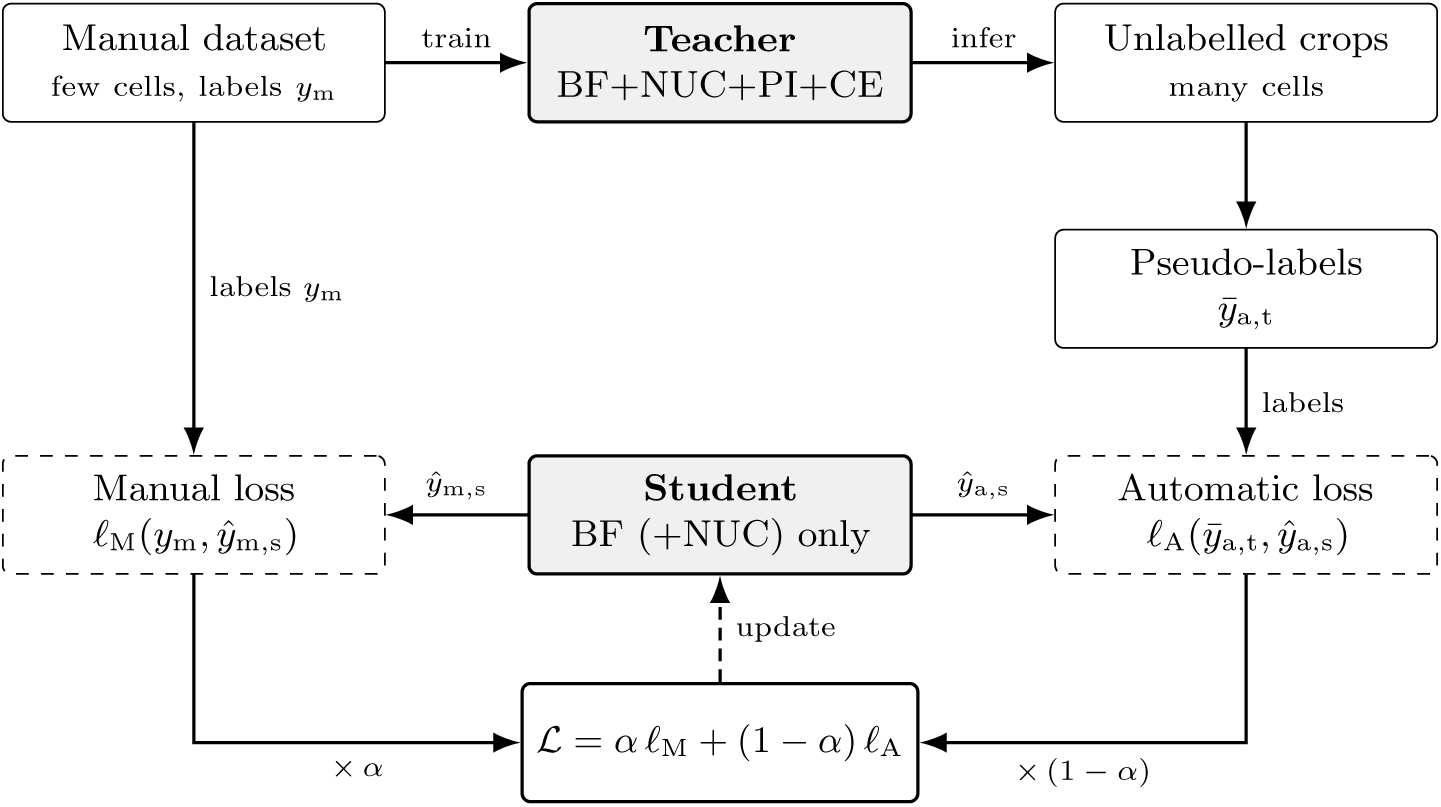
Scheme of pseudo-labeling approach. The teacher is trained on a small, manually labeled 4-channel dataset and then labels a larger pool of unlabeled crops. The student, restricted to BF (or BF+NUC), makes predictions on both sets; the manual loss *ℓ*_M_ and the automatic loss *ℓ*_A_ are combined with weights α and 1 − α (Eq. 2), and the combined loss updates the student (dashed arrow).

**Fig 3.**
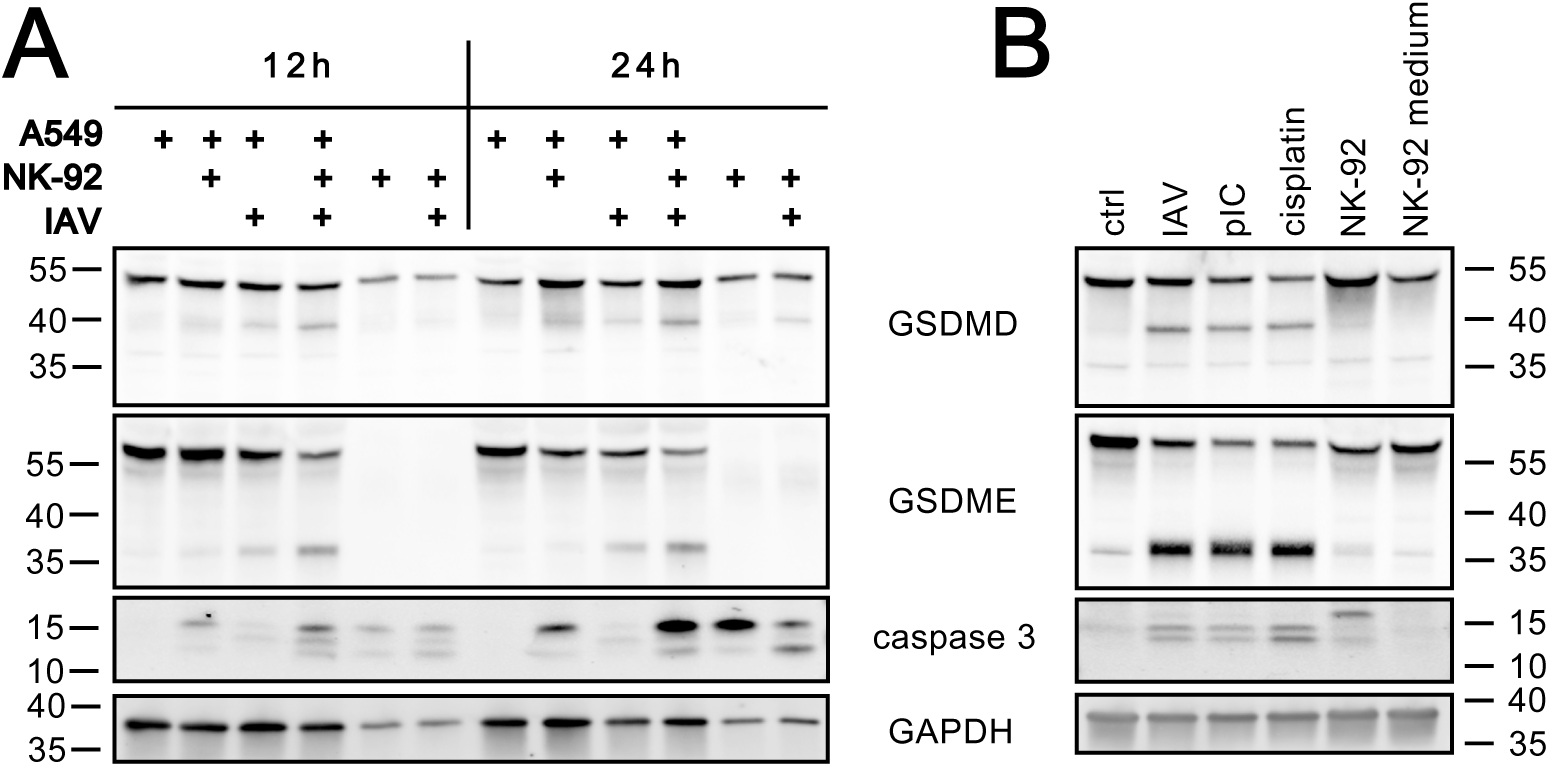
Proteolytic processing of caspase-3 and gasdermins D and E. (**A**) A549 cells were co-cultured with NK-92 cells, infected with influenza A virus (IAV; MOI = 1), with (or without) NK-92 cells added 4 h p.i. at an effector-to-target ratio of 1:1. Mock- or IAV-infected NK-92 cells were included as controls. Samples were harvested at 12 and 24 h post-treatment. (**B**) Western blot analysis of A549 cells at 24 h following IAV infection (MOI = 1), stimulation with 0.1 *µ*g/mL poly(I:C), treatment with 10 *µ*M cisplatin, or co-culture with NK-92 cells; A549 cells incubated in NK-92 culture medium (without NK-92 cells) served as an additional control. Immunoblots show full-length and cleaved forms of gasdermin D (GSDMD) and gasdermin E (GSDME), cleaved caspase-3, and GAPDH as a loading control. Western blot analysis of cleaved caspase-3 shows three bands, which are expected to correspond to the large-subunit fragments of cleaved caspase-3, which have weights of approximately 20, 18, and 17 kDa. Prestained molecular weight markers are shown for approximate reference only: on the gradient Tris-glycine gels used here, they migrate anomalously, and the bands therefore appear at positions between the [10] and [15] kDa markers. Our band assignment is based on the characteristic pattern of three bands (a strong upper band and two lower bands) rather than on the marker positions only.

### Model training benefits for inclusion of temporal dimension

We process live confocal images with a 3-frame window to determine the onset of a lytic bubble. For this purpose, we use the custom CNN and ViT-B/16 (ViT) models, which were trained on the following channel combinations: all four channels PI+CE+BF+NUC, PI+NUC, CE+NUC, BF, BF+NUC. In our setup, the NUC channel is used to extract regions of interest and is therefore always available. However, a different region-of-interest extraction approach could allow one to use only the BF channel.

Analysis of a three-frame sequence has two advantages: it allows one to determine when pyroptosis starts, and it improves pyroptotic cell detection by providing temporal information that is especially helpful for a dynamic process. In Fig. 4 we show that when CNN and ViT models are trained on three consecutive frames, the achieved Precision–Recall Area Under the Curve (PR AUC) values are significantly larger than when the model is trained on a single (middle) frame. The difference is especially pronounced for CNN. In the further analysis, we restrict ourselves to the ViT and CNN model variants that account for the temporal dimension.

**Fig 4.**
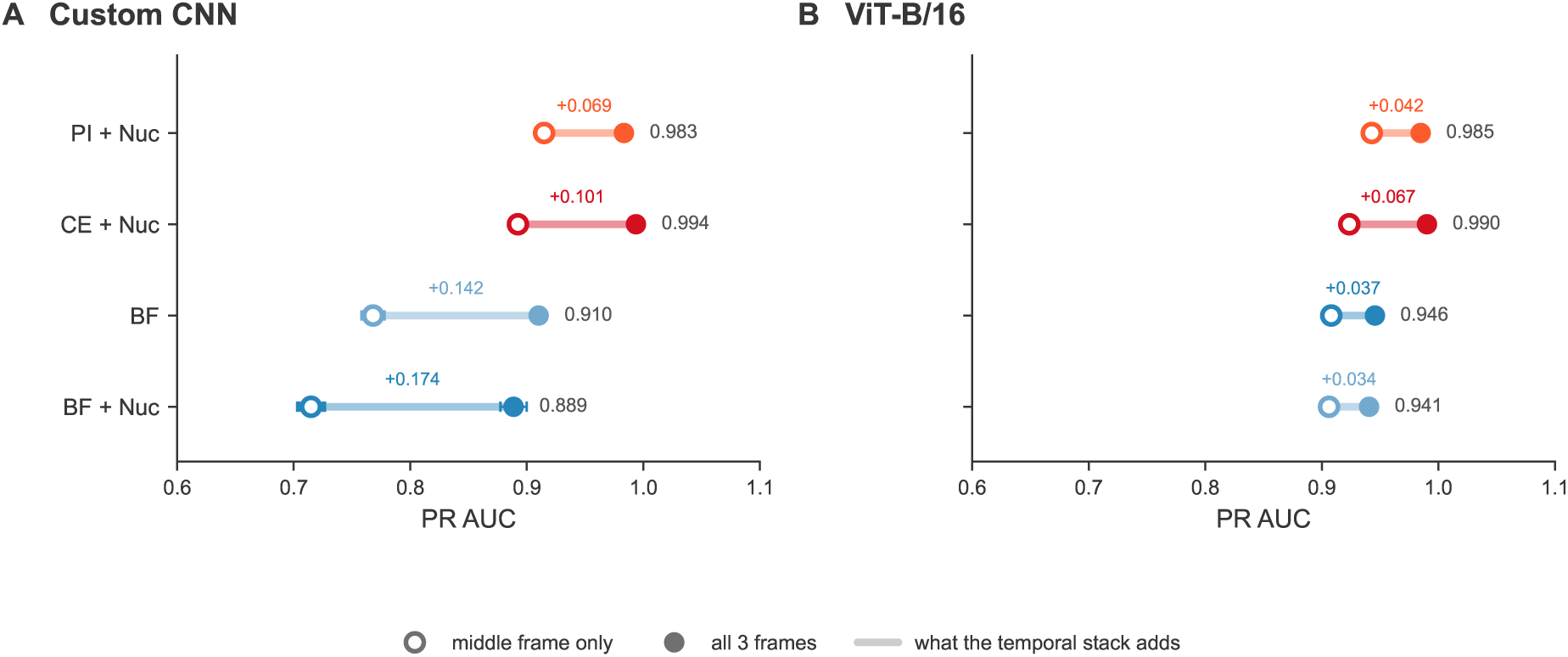
Comparison of training on the middle frame to training on all frames for CNN (**A**) and ViT (**B**). Using temporal information gives better results, especially for the CNN.

For Fig. 4, both models were trained on the full training set (4152 cells), consisting of 80% of the annotated cells, and evaluated on the 10% test split. When training is performed on three consecutive frames using cell-death channels (PI or CE), PR AUC reaches 0.98-0.99 for both models. When training uses BF or BF and NUC channels, ViT reaches PR AUC close to 0.94, outperforming CNN, which achieves about 0.89 and 0.91 (for BF and BF + NUC, respectively); see Tables S1 and S2.

### Inclusion of cell death channels allows for training on small datasets

In Figs. 5A and 5B we report how PR AUC of both models changes with the increasing fraction of the training set used for training. For the three considered channel combinations that include one or two death channels (PI or CE) the PR AUC value increases abruptly to about 0.97 for CNN and 0.95 for ViT after training on 3% of the training set only (Fig. 5A and Tables S1 and S2). This is in contrast to training performed on BF or BF + NUC when PR AUC increases more gradually (Fig. 5B). In this case, ViT performs much better than CNN, reaching PR AUC about 0.77 for 3% of the training set and 0.94 for the full training set (Tables S1 and S2). For training on BF only using the smallest training sets (3% or 5%), CNN gives PR AUC values about 0.2 lower than ViT, while for the full training set the difference between models decreases to 0.05 (Tables S1 and S2). The markedly better performance (i.e., higher PR AUC) of ViT after training on a small dataset may be due to pretraining. Pretraining on general datasets like ImageNet allows the model to better recognize contours, which are key to BF image classification, particularly pyroptotic bubble contours.

**Fig 5.**
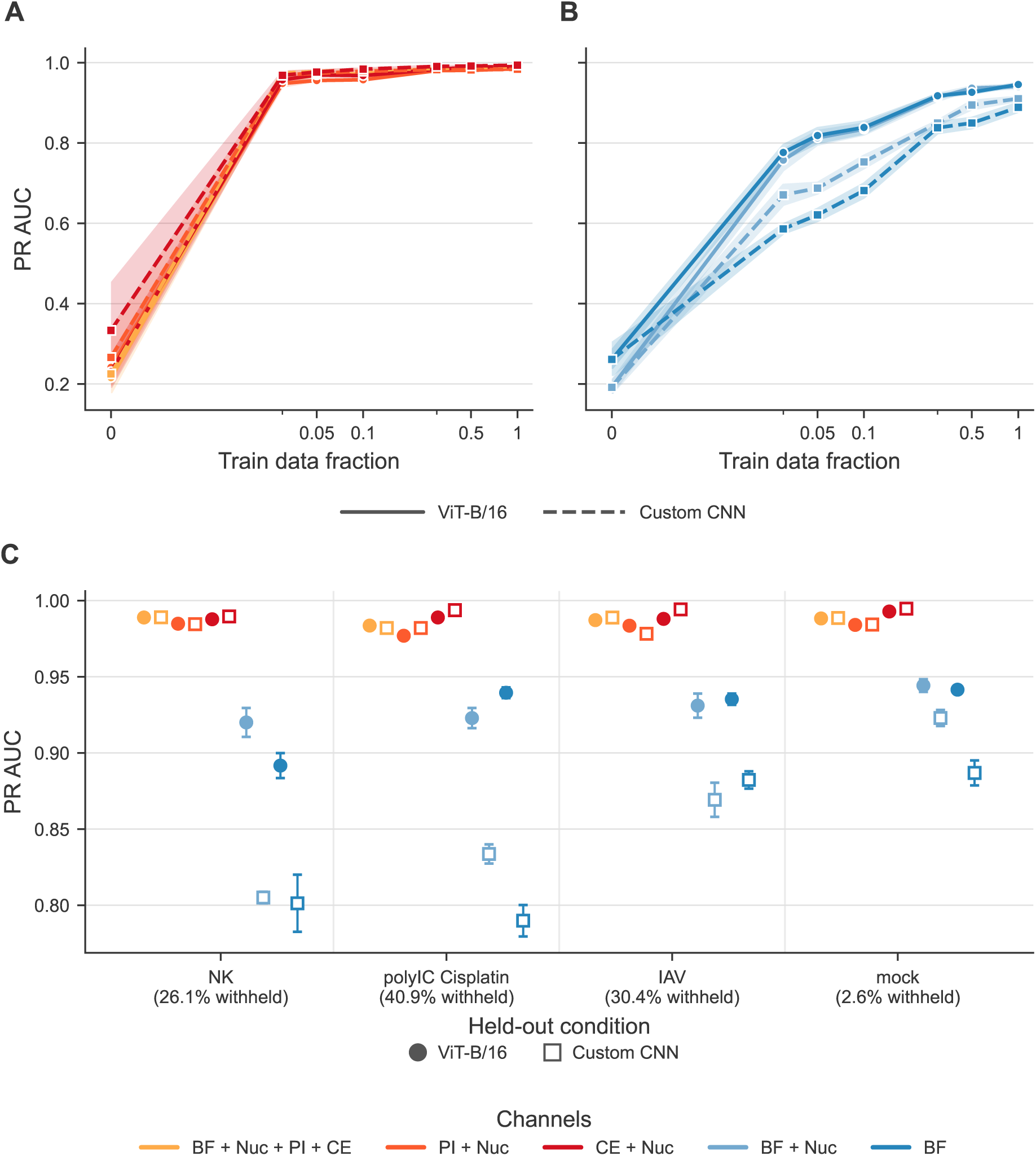
Performance of the CNN and ViT trained on the manually annotated dataset. **A and B** PR AUC of the custom CNN and ViT trained on several combinations of channels. Combinations in (A) include at least one cell death channel (PI or CE), which are absent in (B). The *x* axis corresponds to the fraction of the training set used for the model training. Models trained with death-related channel achieve high PR AUC even for the small fraction of the labeled dataset (A). However, without them, the PR AUC rises when adding more data and does not saturate for the whole dataset. This suggests that this models could benefit from adding more data. **C** Performance of the model trained on all conditions except the held-out one and evaluated on this condition. Condition NK denotes all experiments that include NK-92 cells, either with or without infection with IAV. Similarly condition IAV denotes all experiments with IAV, either with or without NK-92 cells. The number of withheld cells is provided below each condition

The ability to train the model using one or two death channels on a 3% portion of the training set, comprising 125 cells, is consistent with the observation that when the whole training set is used, one epoch is sufficient for training (Fig. S1). Since the chosen batch size is 128, a single epoch includes about 30 gradient descent steps, with each step using a sufficiently large number of cells to be representative. Therefore, single-epoch training on the full dataset yields performance similar to training with the smallest training-set fraction over tens of epochs. Correspondingly, we observe that models trained without a death-related channel require many more epochs to converge (Fig. S1), as in this case the batch does not contain enough cells to be representative.

To assess generalization of the CNN and ViT models across experiments using different cell-death-causing agents, we performed the ‘hold-one-condition-out’ numerical experiment (Fig. 5C). Part of the dataset corresponding to a given biological condition (presence of NK, poly(I:C) stimulation, IAV infection, or mock) is removed from the training set, and the model trained on the remaining conditions is evaluated on the held-out condition. We observe that both CNN and ViT models, when trained using any of the death channels, generalize nearly perfectly, retaining PR AUC above 0.975, with the best results obtained for the custom CNN using CE + NUC channels. In the latter case, PR AUC remains close to 0.99 even when the model is trained on experiments without NK-92 cells and evaluated on experiments with NK-92 cells. Generalization of models trained without cell-death channels is weaker, especially for a custom CNN, for which PR AUC decreases by about 0.10 (when NK experiments are dropped out) compared with training and testing on the respective splits. For ViT, the decrease is smaller, and PR AUC remains at 0.90 or higher.

### Pseudo-labeling improves performance on brightfield

Training including any of the cell death channels performed on 3% of the training set (consisting of 125 cells) allows both models to reach PR AUC values exceeding 0.95. In contrast, training on BF or BF+NUC requires much larger datasets. This suggests using the first variant as a ‘teacher’ model to pseudo-label additional cells for the ‘student’ model, which is trained only on BF (or BF + NUC).

If only 3% of the dataset had manual labels, training on BF would yield PR AUC of around 0.59 for CNN and 0.78 for ViT (Fig. 6). However, if we used this 3% of annotated data to train a four-channel teacher and label the remaining 97% of the dataset with it, the student trained on BF would yield results very close to those obtained when the whole dataset was labeled manually. This holds for both architectures trained on BF (or BF+NUC). The analysis shows that substantially enlarging the training dataset via teacher pseudo-labeling improves PR AUC, even when teacher labels are less accurate than manual labels.

**Fig 6.**
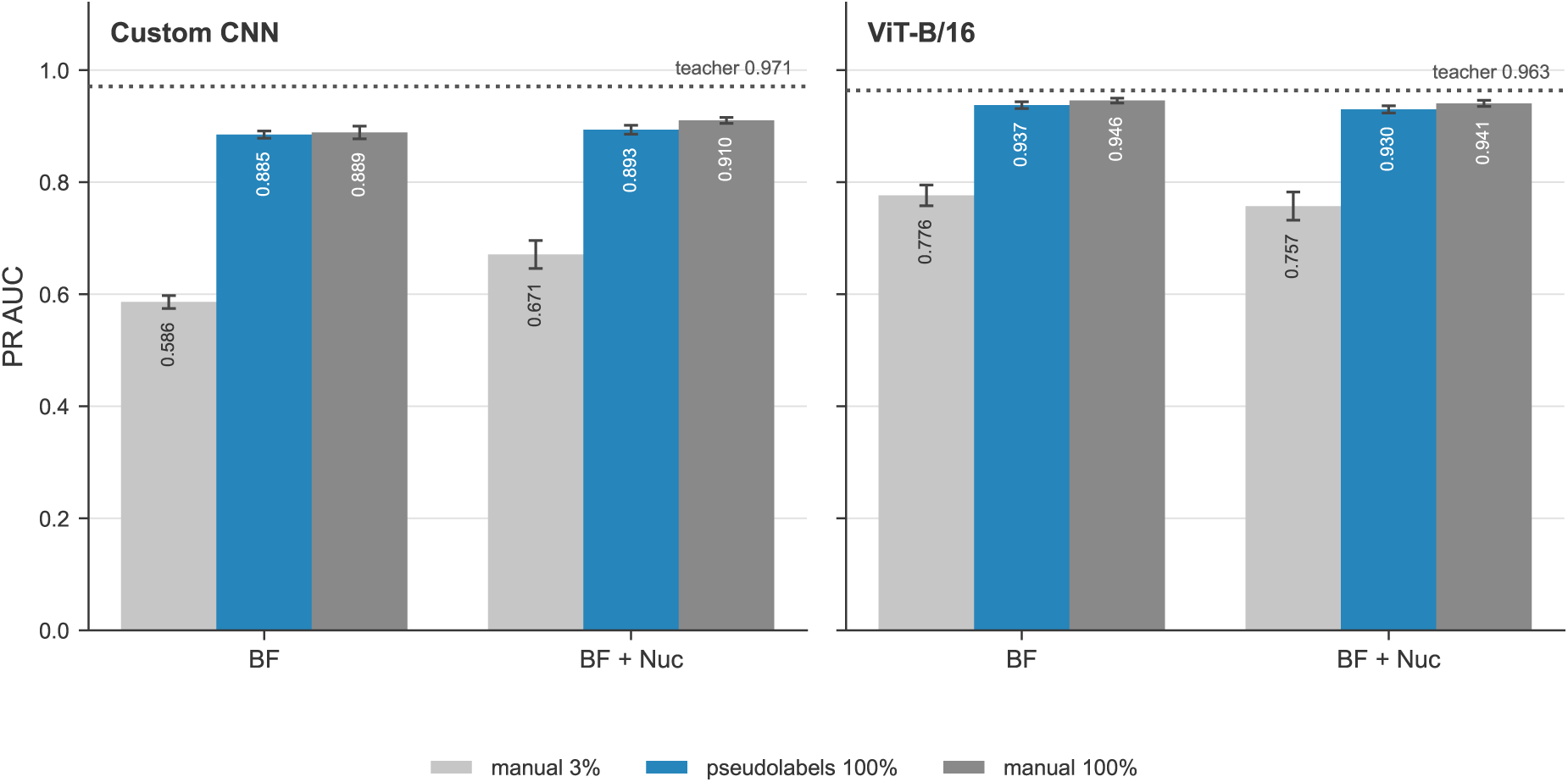
The possible gain from pseudo-labeling. Training a BF or BF+NUC model on 3% of manually labelled dataset (light grey) gives far worse performance than using 3% of dataset to train the teacher (using all channels) and train on pseudolabels produced by teacher (blue). Training on pseudolabels (blue) gives in fact comparable results to training on manually labelled dataset (dark grey). This scenario is limited by the fact, that the relabeled dataset was still curated by a human.

So far, we have shown that pseudo-labeling works when the teacher annotates the same human-selected dataset. During the annotation process, the annotator had the option to exclude cases they were not sure about. Moreover, the positive cases were selected for the very specific moment: the start of the lytic bubble formation. To demonstrate the benefits of pseudo-labeling in more natural conditions, we use the teacher to annotate the (large) automatic dataset with the unfiltered pool of cells. We ask whether using such lower-quality data in the student training could also improve the model’s performance. The student performance is evaluated on the same manually annotated splits as before.

When the student is trained only on teacher-annotated cells, its performance increases with the size of the teacher-annotated set and the size of the manually annotated set used to train the teacher (Fig. 7A). For CNN, the second dependence is less visible; using more than 10% of the manually annotated training set does not increase performance (Tables S1 and S2). When the manually annotated set is small, it is highly beneficial to use teacher-student pseudo-labeling rather than training only on the manual dataset. However, when the full manual training set is used (4152 cells), the addition of teacher pseudo-labels improves the overall performance by less than 0.02.

**Fig 7.**
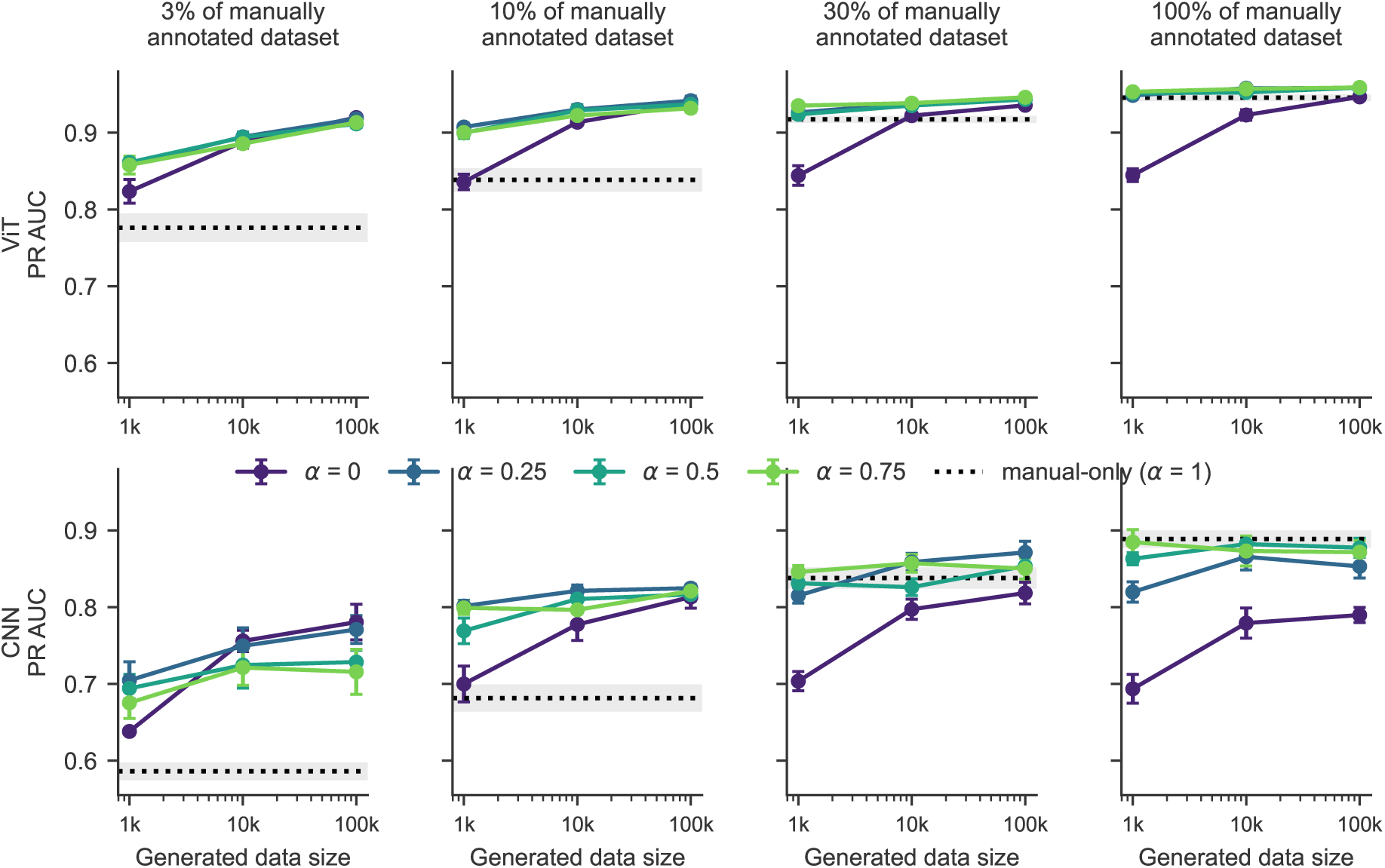
PR AUC for student training using BF channels on uncurated pool. PR AUC of the students models: CNNs and ViTs trained on BF channel, compared with the same architecture trained on a given fraction of the manual training dataset. Errorbars correspond to the errors of the mean (n = 5 seeds).

The performance depends more strongly on the choice of the student’s architecture than on the teacher’s (Fig. S5). ViT student outperforms the CNN student, while the ViT teacher is comparable to or slightly worse than the CNN teacher.

The addition of manually annotated data during student training (α *>* 0) is beneficial, especially when the automatically generated dataset is smaller than 10^5^. Not surprisingly, the optimal value of the coefficient α, which describes the relative contribution of manually-labeled data to training, increases with the size of the manually annotated dataset and decreases with the size of the teacher-annotated dataset (Fig. 7B). Numerical data showing an increase in PR AUC due to the inclusion of pseudo-labels in training is given in Table 2.

**Table 2.** Comparison of performance (PR AUC) of model trained on manual labels alone and jointly with pseudolabels.

| **Model** | **Channels** | **Manual fraction** | **Manual only** | **Manual + pseudo-labels** | **Difference** |
|---|---|---|---|---|---|
| ViT | BF + NUC | 0.03 | 0.757 ± 0.025 | 0.908 ± 0.005 (*α* = 0.5) | **+0.151 ± 0.026** |
|  |  | 0.1 | 0.834 ± 0.014 | 0.936 ± 0.003 (*α* = 0) | **+0.102 ± 0.014** |
|  |  | 0.3 | 0.913 ± 0.009 | 0.947 ± 0.003 (*α* = 0.25) | **+0.033 ± 0.009** |
|  |  | 1 | 0.941 ± 0.005 | 0.954 ± 0.002 (*α* = 0.75) | **+0.014 ± 0.006** |
|  | BF | 0.03 | 0.776 ± 0.019 | 0.920 ± 0.003 (*α* = 0) | **+0.143 ± 0.019** |
|  |  | 0.1 | 0.839 ± 0.015 | 0.942 ± 0.006 (*α* = 0.25) | **+0.103 ± 0.017** |
|  |  | 0.3 | 0.917 ± 0.004 | 0.946 ± 0.001 (*α* = 0.75) | **+0.029 ± 0.005** |
|  |  | 1 | 0.946 ± 0.003 | 0.959 ± 0.001 (*α* = 0.75) | **+0.013 ± 0.003** |
| CNN | BF + NUC | 0.03 | 0.671 ± 0.025 | 0.800 ± 0.012 (*α* = 0.25) | **+0.129 ± 0.028** |
|  |  | 0.1 | 0.753 ± 0.016 | 0.845 ± 0.016 (*α* = 0.5) | **+0.092 ± 0.022** |
|  |  | 0.3 | 0.850 ± 0.006 | 0.881 ± 0.006 (*α* = 0.5) | **+0.031 ± 0.008** |
|  |  | 1 | 0.910 ± 0.005 | 0.915 ± 0.003 (*α* = 0.75) | +0.005 ± 0.006 |
|  | BF | 0.03 | 0.586 ± 0.012 | 0.780 ± 0.023 (*α* = 0) | **+0.194 ± 0.026** |
|  |  | 0.1 | 0.682 ± 0.018 | 0.825 ± 0.005 (*α* = 0.25) | **+0.143 ± 0.018** |
|  |  | 0.3 | 0.838 ± 0.014 | 0.871 ± 0.015 (*α* = 0.25) | +0.033 ± 0.020 |
|  |  | 1 | 0.889 ± 0.011 | 0.885 ± 0.016 (*α* = 0.75) | −0.004 ± 0.020 |

Note: Values are mean ± s.e.m. across 5 (manual only) and 4 (manual + pseudo-labels) random seeds. Manual fraction is the share of the manually annotated training split used, either directly (manual only) or to train the teacher, which then labels crops from the uncurated pool. Teacher and student share the same backbone. The pseudo-label column reports the best setting over the mixing coefficient *α*. Difference is pseudo-labels minus manual only; its error is the two standard errors added in quadrature, and it is bolded where |Δ| ≥ 2 s.e. .

Fig. S3 reports the effect of admitting into the automatic training set only those crops on which the teacher’s confidence exceeds a given threshold, while keeping the total number of training samples constant (∼100,000) across thresholds. Since we did not observe the improvement when restricting the examples to the cases in which the teacher was more sure, we abstained from implementing confidence thresholding in other scenarios.

## Discussion

Distinguishing between apoptosis and lytic cell death modes at the single-cell level is important for the analysis of malignant processes. Here, we proposed a pseudo-labeling approach in which a teacher model trained on all available channels is employed to annotate a large dataset for training a student model that relies only on brightfield (or brightfield and nuclear channel). Both the teacher and the student use a rolling time window comprising three confocal images, which improves classification compared with single images and allows us to determine the time of lytic bubble appearance. The teacher-student approach is motivated by the substantial performance gap between models trained with and without cell death related channels like Propidium Iodide or CellEvent. With these channels included, we were able to achieve a good performance even for a small fraction of the annotated samples. Cytoplasm released during membrane rupture is clearly visible in these channels, since the death-related stain is bright in the cytoplasm. In this regime, a small training dataset comprising 125 cells allows us to reach PR AUC above 0.95 for both models. The use of death-related channels also improved generalization to new experimental conditions. Without cell death-related channels, performance degrades markedly: PR AUC is around 0.76 for ViT and even lower for CNN when trained on 125 cells, and remains below 0.95 even for the full training dataset of 4152 cells. The task is considerably harder when the network has access only to BF+NUC or BF alone. Although the border of the lytic bubble is visible in the BF channel, it is harder to distinguish in high-entropy images. From an experimental perspective, however, it is desirable to rely on the readily available brightfield alone, as it leaves fluorescent channels available for monitoring other processes. Performance in the BF+NUC and BF-only settings continues to improve as more data are added, suggesting that these models are not saturated even for the full training dataset and that a larger training set could yield further gains. Since additional manual annotation is expensive, a pseudo-labeling pipeline offers a way to obtain such data at a low cost.

Indeed, pseudo-labeling improved performance compared to training solely on manually labeled data. The size of the manually annotated dataset could be reduced approximately 10-fold without any decrease in performance. The smaller the manual dataset, the greater the gain from adding automatically labeled samples.

The CNN model achieved slightly better results than ViT when lower-entropy cell death-related channels were available. However, on BF or BF+NUC, ViT performed substantially better regardles of size of manually annotated dataset. This can be explained by the fact that ViT was pretrained on ImageNet and could generalize knowledge from other domains, while CNN was trained solely on our dataset. It must be noted that, due to the much larger number of parameters, ViT training time is around 10 times longer than CNN.

Several previous studies of cell death classification, instead of manual annotations, assigned death modality based on the treatment cell population received, using a specific agent [11–13]. This removes most of the annotation effort, but it assumes that all cells respond to a treatment in the same way, and that classifier is not using the other features than cell morphology that can be associated with the treatment. In our case we observed both lytic and non-lytic cell death types under every treatment condition. Similarly, Vicar et al. found both apoptotic and lytic morphotypes among cells exposed to the same dose of doxorubicin [14], and Centofanti et al. had to remove presumably mislabeled cells from their treatment-defined classes before training [12]. Annotating individual cells does not rely on the assumption of cell population homogeneity. It also ties each label to a defined morphological event and its time point (here, the onset of lytic bubble formation), rather than to the well as a whole. The price is annotation effort, a limitation that our teacher–student approach is designed to reduce.

Several limitations should be noted. The teacher requires channels connected to cell death at training time, even though the student does not, so the approach reduces rather than removes the need for fluorescent labeling. Distinguishing between different lytic death types (like pyroptosis and secondary necrosis) would require additional analysis.

All our data were harvested using a single imaging platform and a single epithelial cell line (A549), so the transferability of the trained models to other setups remains untested. We do not expect that ideal generalization of the model trained on different cell lines, responding to different stimuli and visualized in different conditions is feasible. In particular, analysis of non-adherent cells with a different initial morphology would be challenging. For example, when we run the Wang et al. model [15] on our data, we achieved performance equivalent to random class assignment. Since the Wang et al. dataset is not publicly available, we have not used it to evaluate the generalization of our models.

This suggests that zero-shot generalization of the model trained on a different cell line imaged using different microscopy settings is not feasible. Instead, increasing the number of published datasets could enable the training of more comprehensive models that other researchers could use, possibly after additional tuning for specific experiments. For this reason, we emphasize the importance of the pseudolabeling pipeline, because it allows to adjust to new experimental data acquired in the different setup with very limited annotation budget.

## Conclusion

Our study demonstrates the potential of pseudo-labeling to transfer knowledge from marker-rich to marker-poor biological imaging datasets. A teacher model is trained on the very limited number of manually annotated samples with the use of cell death-related channels, which are later used to train brightfield-only student. For example, in this way, even using fewer than two hundred samples, we obtained a brightfield-only model with a performance comparable to that of the model trained on four thousand brightfield-only samples.

Where annotating large amounts of data is not feasible, pseudo-labeling offers a route to improved performance. This procedure should be generic enough to transfer to other single-cell phenotyping problems in live-cell microscopy, in particular to other morphologically defined cell death events for which fluorescent reporters are ambiguous or unavailable.

We introduce a publicly available dataset of single-cell crops annotated for the onset of lytic bubble formation. To our knowledge this is the first freely available dataset providing per-cell, time-resolved annotations of this event across several biological conditions and five imaging channels, which makes it possible to investigate how detection performance depends on the available imaging modalities, the amount of annotated data, and the biological condition. We hope that our dataset can contribute to the development of models trained on multiple cell lines and to better evaluation of generalization to different cells.

## Data availability statement

The manually annotated single-cell image dataset is publicly available on Hugging Face at https://huggingface.co/datasets/kaczyniec/pyroptosis_classification and the automatically mined (pseudo-labeled) dataset at https://huggingface.co/datasets/kaczyniec/pyroptosis-classification-automatic. Weights of the models can be found at https://huggingface.co/kaczyniec/lytic-bubble-classification. The code used to train and evaluate the models is available on GitHub at https://github.com/Kaczyniec/lytic-bubble-classification. Annotated parts of the experiments are deposited on Zenodo at https://doi.org/10.5281/zenodo.25391882.

## Declaration on usage of Large Language Models (LLMs)

During the preparation of this work the authors used Claude Opus 5.5 in order to help with the coding process and to improve language and readability. After using this tool, the authors reviewed and edited the content as needed to ensure the content is accurate and valid. The authors ensure all statements in the article reporting hypotheses, interpretations, results, conclusions, limitations, and implications of the study represent the authors’ own ideas and take full responsibility for the content of the article.

## Acknowledgments

This work was supported by the National Science Centre, Poland (https://ncn.gov.pl) grant 2023/51/B/NZ6/02951 to T.L. The funder had no role in study design, data collection and analysis, decision to publish, or preparation of the manuscript.

## SUPPORTING INFORMATION

**Table S1.**
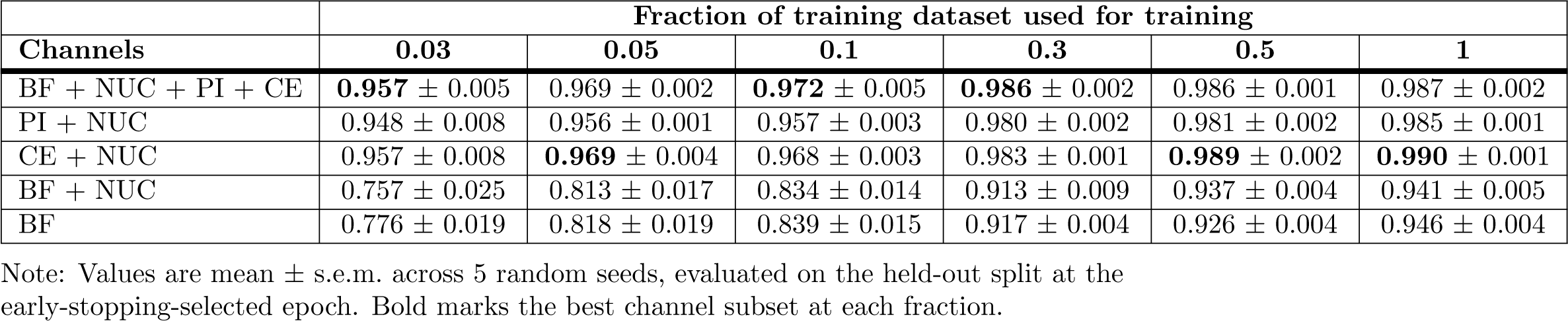
PR AUC of ViT as a function of the training data fraction.

|  | **Fraction of training dataset used for training** |  |  |  |  |  |
| **Channels** | **0.03** | **0.05** | **0.1** | **0.3** | **0.5** | **1** |
|---|---|---|---|---|---|---|
| BF + NUC + PI + CE | **0.957** ± 0.005 | 0.969 ± 0.002 | **0.972** ± 0.005 | **0.986** ± 0.002 | 0.986 ± 0.001 | 0.987 ± 0.002 |
| PI + NUC | 0.948 ± 0.008 | 0.956 ± 0.001 | 0.957 ± 0.003 | 0.980 ± 0.002 | 0.981 ± 0.002 | 0.985 ± 0.001 |
| CE + NUC | 0.957 ± 0.008 | **0.969** ± 0.004 | 0.968 ± 0.003 | 0.983 ± 0.001 | **0.989** ± 0.002 | **0.990** ± 0.001 |
| BF + NUC | 0.757 ± 0.025 | 0.813 ± 0.017 | 0.834 ± 0.014 | 0.913 ± 0.009 | 0.937 ± 0.004 | 0.941 ± 0.005 |
| BF | 0.776 ± 0.019 | 0.818 ± 0.019 | 0.839 ± 0.015 | 0.917 ± 0.004 | 0.926 ± 0.004 | 0.946 ± 0.004 |

Note: Values are mean ± s.e.m. across 5 random seeds, evaluated on the held-out split at the early-stopping-selected epoch. Bold marks the best channel subset at each fraction.

**Table S2.**
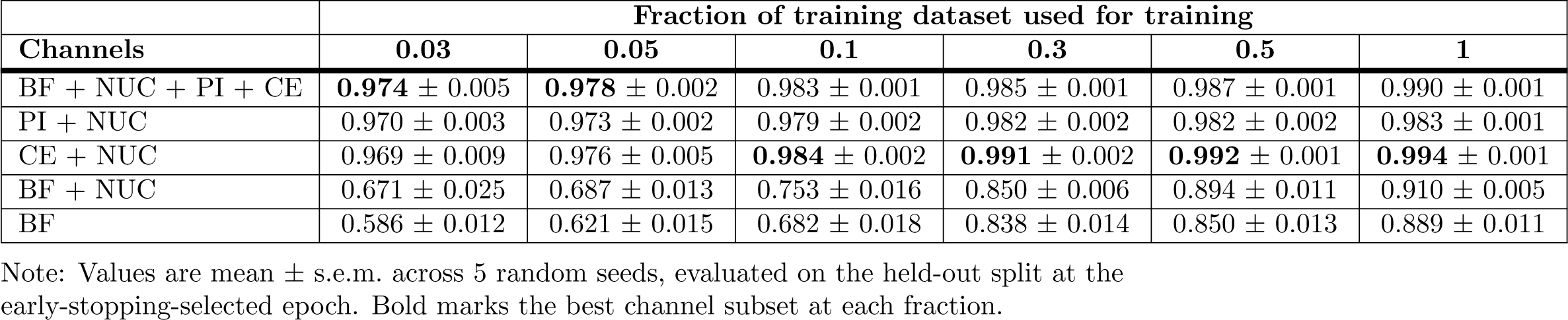
PR AUC of CNN as a function of the training data fraction.

**Fig S1.**
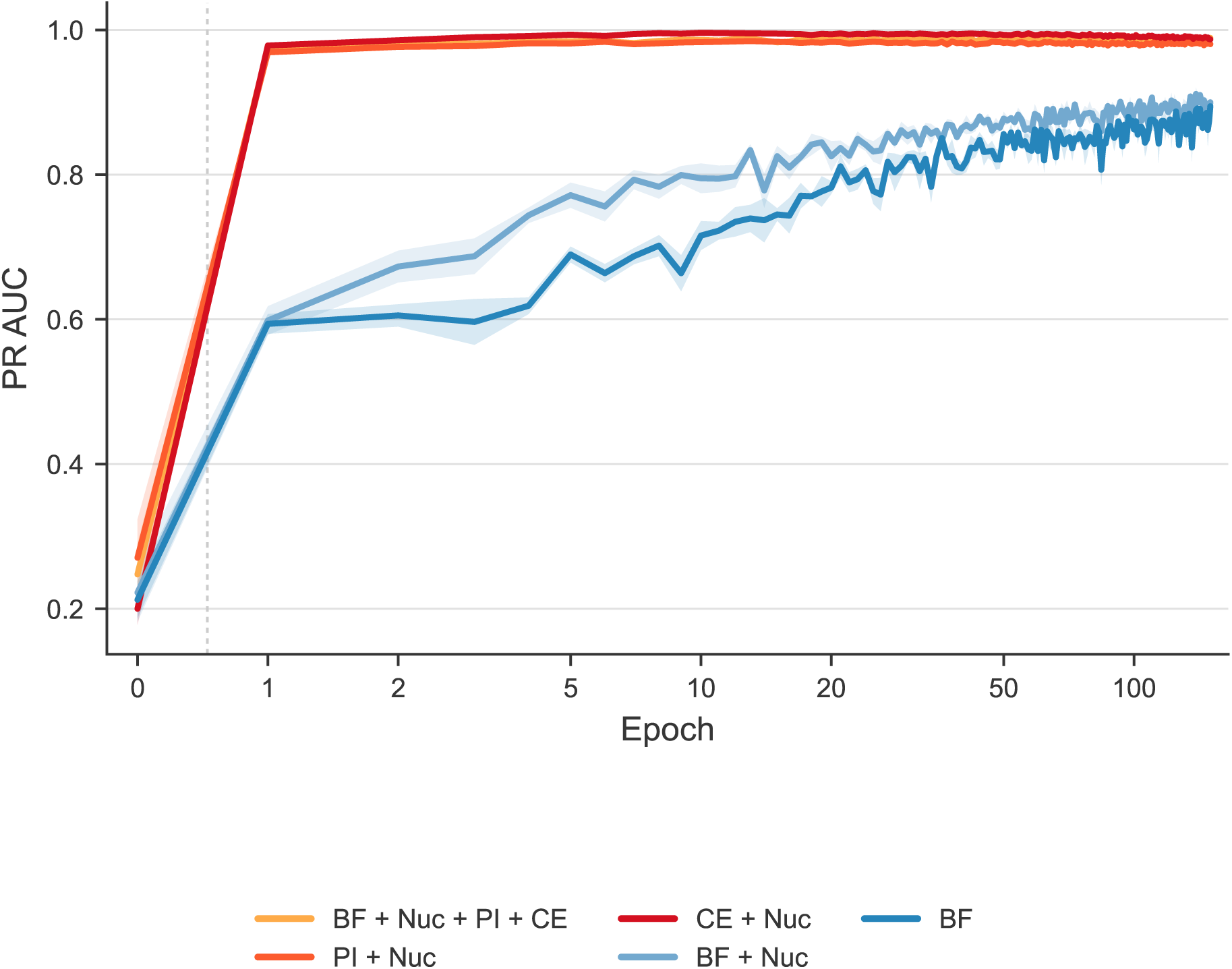
PR AUC (on the validation set) during CNN model training as a function of epoch. If any cell death channel is included, a single epoch is sufficient for model training; without the cell death channel, PR AUC increases gradually over 100 epochs.

**Fig S2.**
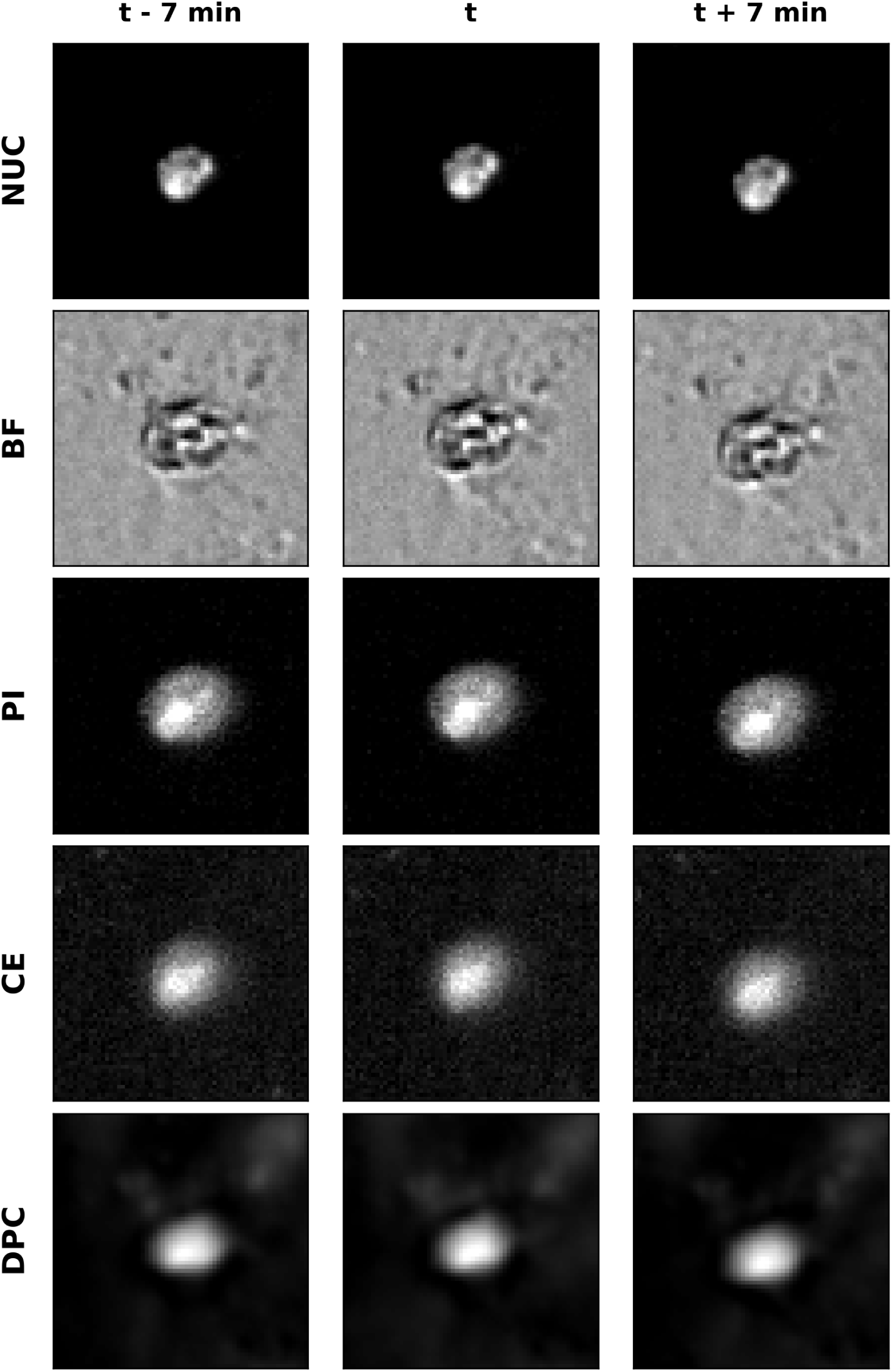
An example five-channel image sequence showing a dying cell. Frames are centered on the nuclei of the cell of interest.

**Fig S3.**
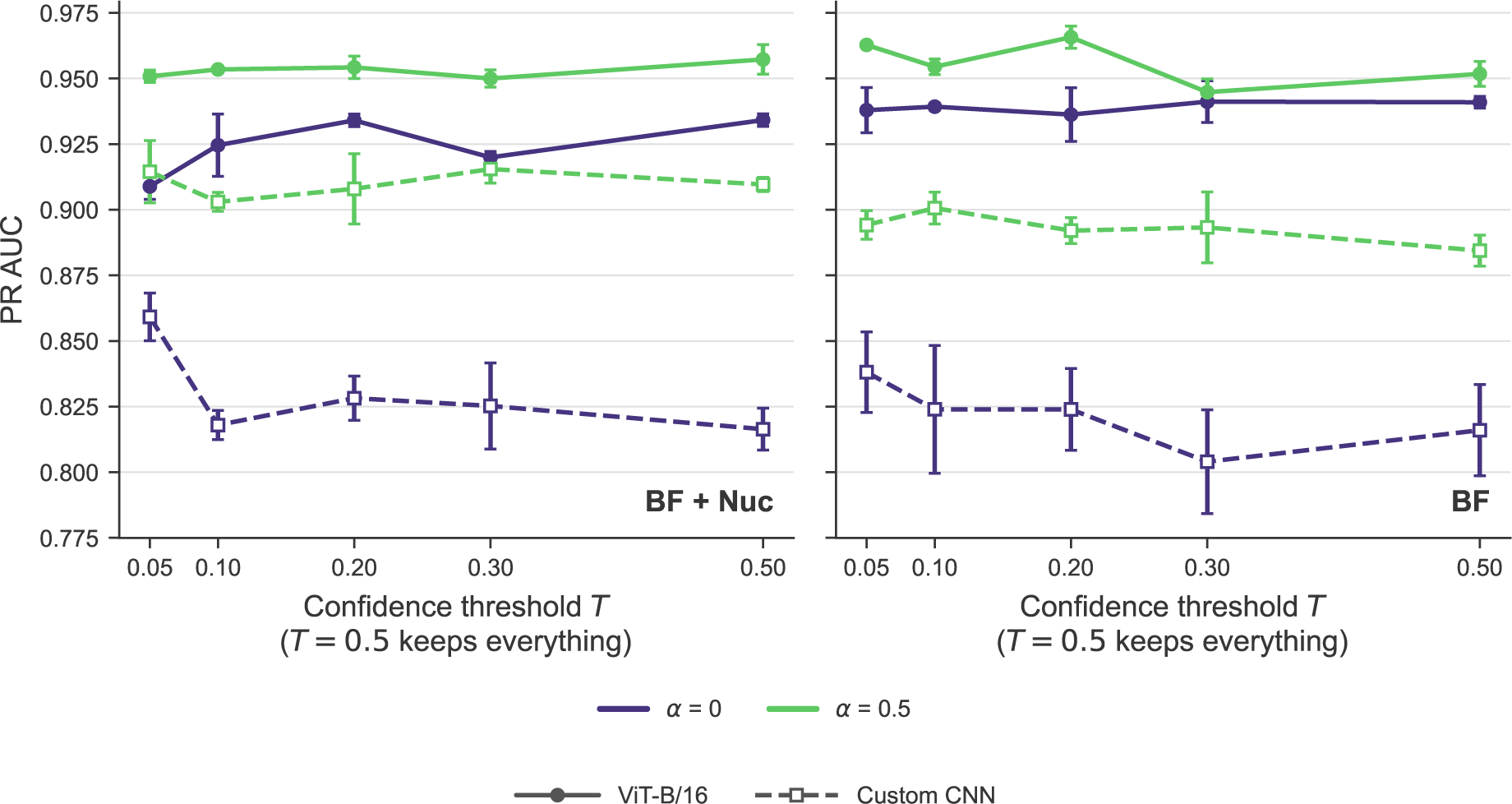
PR AUC as a function of teacher confidence threshold. Only samples on which the teacher confidence exceeds the threshold are included in the training set. The size of the training set remains constant across thresholds (∼100,000 samples).

**Fig S4.**
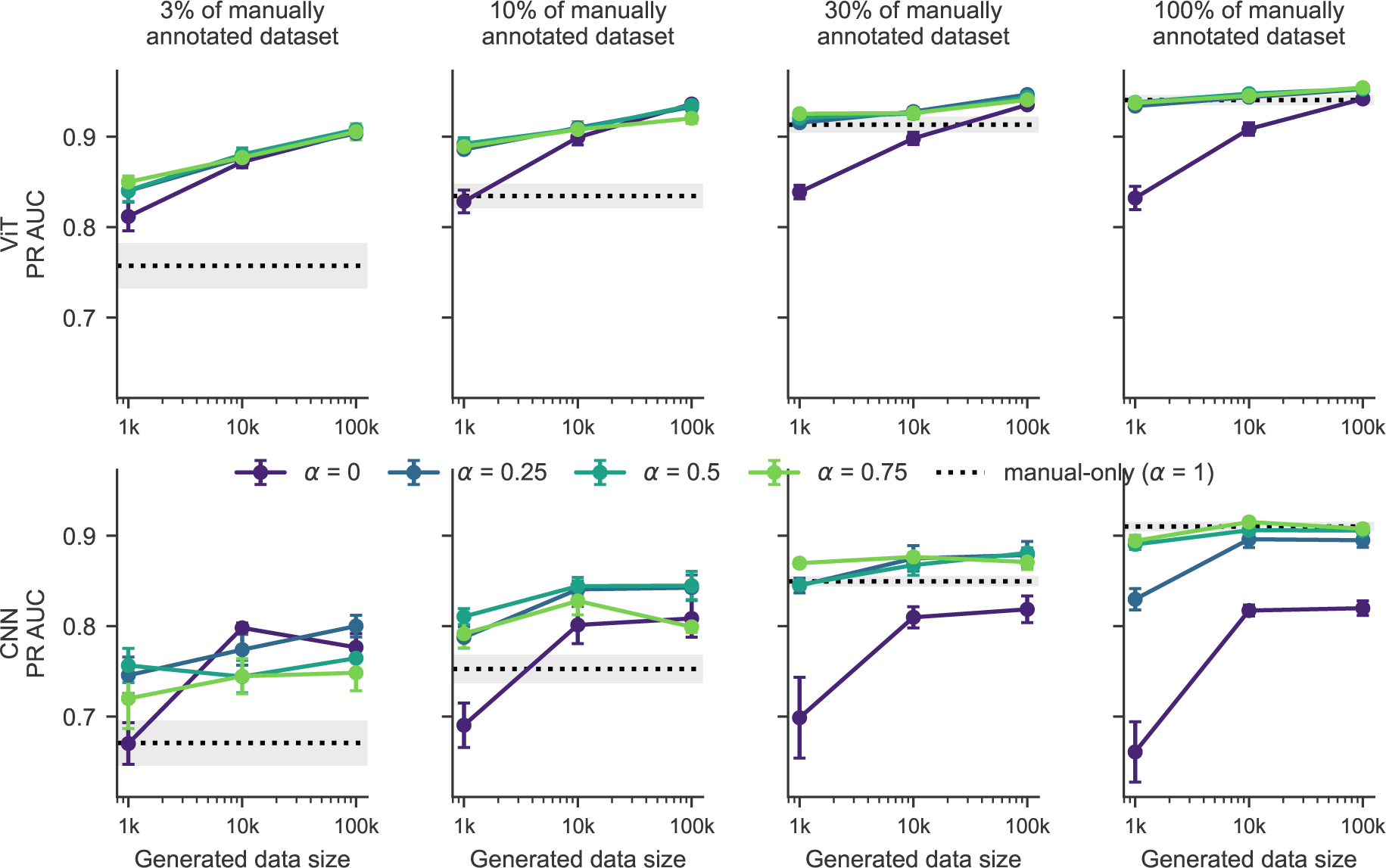
PR AUC for student training using BF and NUC channels on uncurated pool. PR AUC of the student CNNs and ViTs trained on BF and NUC channels, compared with PR AUC for the same architecture trained on a given fraction of the manual training dataset.

**Fig S5.**
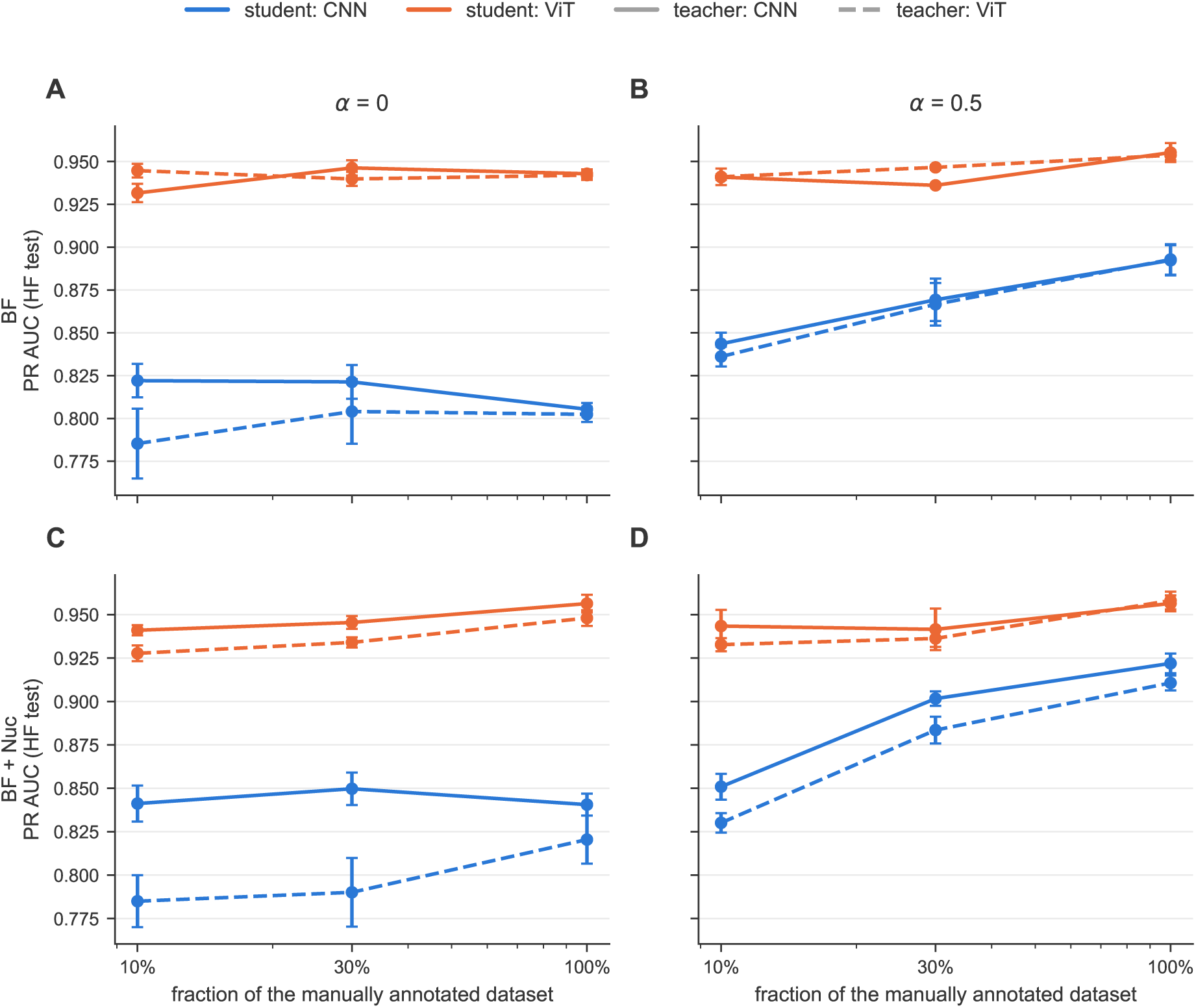
PR AUC achieved for four combinations of student-teacher architectures. Student performance on the held-out test split as a function of the fraction of the manually annotated dataset available to the teacher, for all four teacher → student combinations of the custom CNN and ViT. Line color encodes the type of the student model; line style encodes the type of the teacher model. (A, B) students trained on BF only; (C, D) BF+NUC channel. (A, C) α = 0, i.e., the student is trained on teacher pseudo-labels alone; (B, D) α = 0.5: an even mix of pseudo-labels and manual labels is used. All students were trained on 100,000 pseudo-labeled crops.

